# Median Nerve Microvascularity Across Wrist Positions: A Superb Microvascular Imaging Study

**DOI:** 10.64898/2026.12.15.774278

**Authors:** Judith Reiterer, Jannik Scheuber, Oliver Röhrle, Benedict Kleiser, Christian Bleiler, Justus Marquetand

## Abstract

**Background:** To quantify intraneural vascularity in healthy individuals using Superb Microvascular Imaging (SMI), implement a human-in-the-loop workflow, and characterize the vascular index (VI) across wrist positions and hand dominance.

**Methods:** Twelve healthy adults underwent bilateral 24-MHz longitudinal SMI of the median nerve at nine wrist positions from 40° extension to 40° flexion. The nerve was analyzed frame by frame using the Medical Segment Anything Model 2, and the color-coded pixels within the nerve mask were summarized as VI. Nonparametric repeated-measures analyses were conducted.

**Results:** All 216 hand-position recordings were processed, and vascular signals were detected in every participant. Median VI ranged from 0.171% to 0.513% in the left hand and from 0.401% to 0.597% in the right hand. The global difference among the 18 hand-position combinations was not significant (χ^2^(17) = 24.33, p = 0.111; Kendall’s W = 0.119). Dominant and non-dominant hand summaries did not differ (Wilcoxon W = 53.0, p = 0.301).

**Conclusion:** SMI combined with promptable video segmentation enabled pixel-level quantification of intraneural vascular signals. In this small exploratory sample, no global differences were detected among hand-position combinations or between dominant- and non-dominant-hand summaries.

## INTRODUCTION

Peripheral nerve microvascularity may provide insight into nerve physiology and its response to mechanical conditions. Intraneural blood flow velocity can vary with wrist posture and loading, but its assessment in vivo remains challenging (Wilson et al. 2017; Ehmke, Farias Zuniga, and Keir 2021). Doppler ultrasound enables non-invasive visualization of vascular signals within peripheral nerves; however, the physiological variability of these signals in healthy individuals remains incompletely characterized (Deeg et al. 2023; Yao et al. 2024).

Superb Microvascular Imaging (SMI) uses adaptive clutter suppression to preserve low-velocity flow signals while reducing motion-related tissue artifacts (Artul et al. 2017; Sato et al. 2021). It has enabled visualization of microvascular signals within the median nerve in carpal tunnel syndrome (Chen et al. 2017; Karahan et al. 2018; Yildiran et al. 2021) and in healthy individuals (Deeg et al. 2023). Deeg et al. (2023) detected vascularity in all examined nerve segments but also showed that automated analysis might overestimate vascular content. Reliable quantification, therefore, requires accurate nerve segmentation, robust separation of color-coded vessel signals from artifacts, and normalization to nerve area. A pixel-based vascular index (VI) expresses the proportion of vascular signals within the segmented nerve. Combining promptable video segmentation with automated pixel analysis may facilitate frame-wise analysis of ultrasound recordings, although the reliability and reproducibility of this workflow require validation. The behavior of VI under different physiological and biomechanical conditions has not been established. Wrist position provides a simple model for examining whether joint configuration is associated with median nerve vascularity. Pulsed Wave Doppler studies have reported posture-related changes in median nerve blood-flow velocity during wrist flexion, extension, and fingertip force (Wilson et al. 2017; Ehmke, Farias Zuniga, and Keir 2021). Whether such changes are reflected in a pixel-based VI is unknown because flow velocity and the proportion of color-coded vascular pixels represent distinct endpoints. Similarly, it remains unclear whether vascularity differs between dominant and non-dominant hands.

Therefore, this exploratory repeated-measures study aimed to quantify intraneural vascularity in healthy adults using SMI, implement a human-in-the-loop image-processing workflow, characterize VI across the 18 hand-position combinations, and compare dominant and non-dominant hands.

## MATERIALS AND METHODS

### Study design, ethics, and participants

This prospective exploratory study used a within-participant repeated-measures design and was conducted in accordance with the Declaration of Helsinki. The Ethics Committee of the University of Tübingen approved the study under reference 770/2020BO2. Participants provided oral informed consent prior to data collection. Data were processed in deidentified form. Twelve volunteers (six women and six men) were recruited. Mean age was 31.3 ± 10.7 years (range, 25-59), mean height was 177.3 ± 12.6 cm, and mean body mass was 70.1 ± 13.9 kg. Eleven participants were right-handed, and one was left-handed; two reported smoking. Eligibility required absence of diagnosed carpal tunnel syndrome (CTS), wrist pain, neurological disease, pregnancy, surgery within the preceding 12 months, or a vascular disorder affecting the hand. The available convenience sample was analyzed as a feasibility cohort and was not intended to establish a diagnostic reference interval.

### Positioning and image acquisition

Participants sat on an adjustable therapeutic couch with the shoulder neutral to slightly abducted and flexed, the forearm supinated, and the fingers relaxed. A custom wrist-positioning brace stabilized the forearm, wrist, and fingers (Figure 1). The brace permitted 10° increments from 40° extension through neutral to 40° flexion. Neutral was acquired first to identify the anatomy and familiarize the participant; the order of the remaining eight positions was randomized. Both hands were examined, yielding 18 hand-position conditions per participant and 216 condition-level recordings overall.

**Figure 1.**
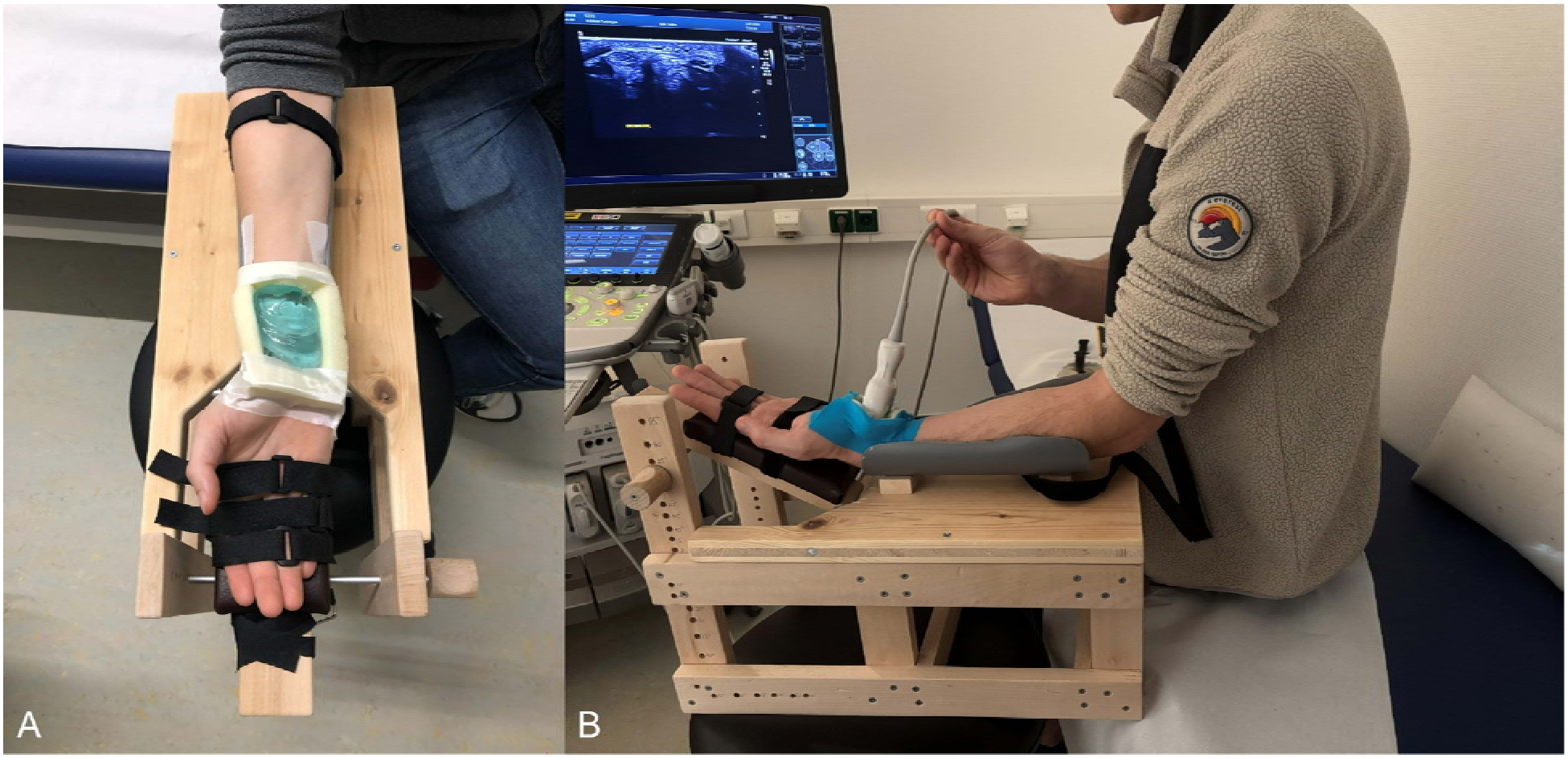
Participant positioning and upper-extremity support during ultrasound acquisition. (A) Wrist positioned at the predefined angle and secured in the custom-made positioning device. (B) Participant seated on the therapeutic couch with the forearm supported and the ultrasound transducer positioned over the wrist within the foam reservoir.

Ultrasound was performed with an Aplio i800 system (software version V4.0 SP0002) and a 24-MHz i24LX8 linear transducer (Canon Medical Systems, Otawara, Japan). The distal wrist crease served as the anatomical landmark. A foam reservoir contained an abundant gel layer between the skin and the transducer to minimize tissue compression (Figure 1). The median nerve was identified in the transverse plane, and the transducer was rotated 90° for longitudinal SMI video acquisition in cSMI mode (color Superb Microvascular Imaging). Imaging depth was 2 cm. The SMI region of interest was defined as a Box ROI measuring 15 × 5 mm and kept constant across all recordings. The SMI frequency was 12.0 MHz, and the focus (C Focus) was set to 50%. Smoothing was set to 7 and time smoothing to 2. The wall/clutter filter was fixed at level 4; the clutter gate was individually optimized between 44 and 49 for each recording. Dynamic range was 24, the gamma value 1.4, and the pivot value 254. Monitor settings were: contrast 42, brightness 90, gamma 2. Videos were recorded at a resolution of 1028 × 920 pixels with a frame rate of 2 frames per second. Video duration varied between recordings depending on the device and could not be manually controlled. The color map setting could not be retrospectively retrieved and is therefore not reported.

### Nerve segmentation

Video frames were extracted from the Digital Imaging and Communications in Medicine (DICOM) files with a custom Python workflow. The median nerve was segmented with Medical Segment Anything Model 2 (MedSAM2), a promptable foundation model for 3D medical image and video segmentation developed by the Bo Wang Lab, University of Toronto (Ma et al. 2025).

To reduce interference from pulsatile vascular signals during segmentation, the video frames were converted to grayscale. After segmentation, the original color frames were restored for subsequent vascular signal analysis. A manually positioned bounding box on the first analyzable frame initialized the mask; when visual review showed loss of the nerve boundary, a second box was placed at the affected frame. Positive and negative point prompts were tested during development but were less stable than bounding-box prompts. The resulting mask sequence was reviewed as an overlay video before binary masks were exported (Figure 2). No independent manual reference segmentation or formal Dice-based validation was available for this feasibility study.

**Figure 2.**
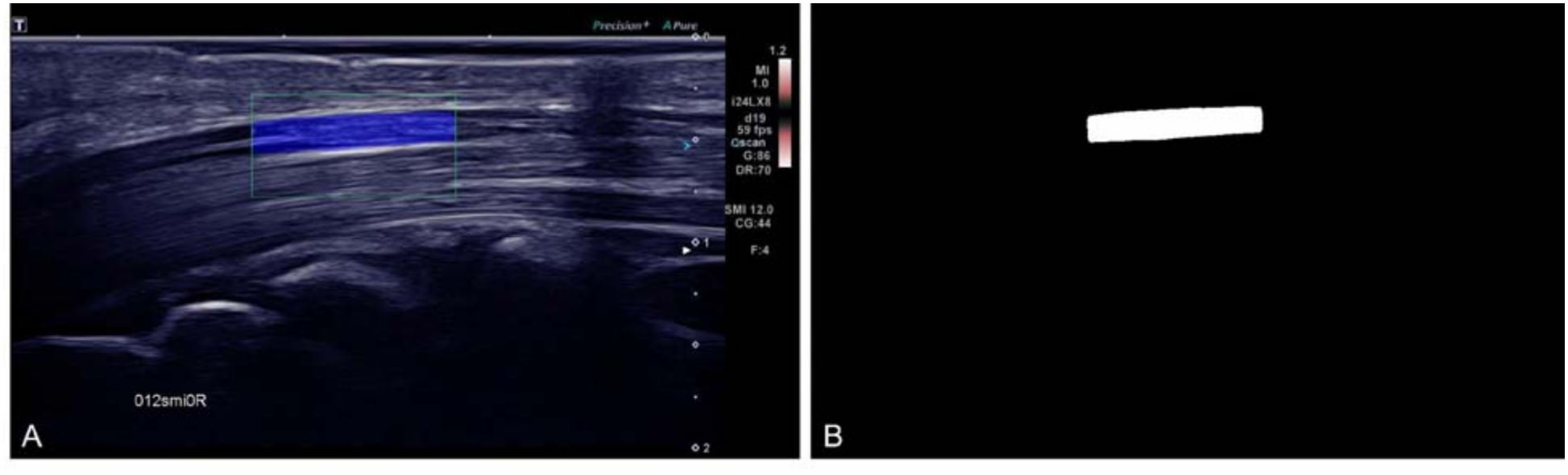
Example of the human-in-the-loop median nerve segmentation. (A) A longitudinal SMI frame with the MedSAM2 nerve mask overlaid in blue. (B) The corresponding binary nerve mask used to restrict vascular-pixel analysis. The displayed participant identifier is a study code. SMI, Superb Microvascular Imaging; MedSAM2, Medical Segment Anything Model 2.

### Vascular signal isolation and vascular index

Analysis was implemented in Python 3.13 (Python Software Foundation, Wilmington, DE, USA) with OpenCV (4.12.0.88), NumPy (2.1.2), pandas (2.2.3), SciPy (1.14.1), pydicom (3.0.1), and Matplotlib (3.9.2). For each frame, the binary nerve mask was applied to the original color image. Frames were converted from blue-green-red (BGR) to hue-saturation-value (HSV) color space, and SMI-colored pixels were isolated with prespecified thresholds of hue 0-45, saturation 50-255, and value 40-255. A bitwise AND operation between the vascular signal mask and the nerve mask retained only vascular pixels within the nerve boundaries. Nerve area was the number of non-zero mask pixels, and vascular area was the number of retained SMI pixels. The analysis sequence is summarized in Figure 3.

**Figure 3.**
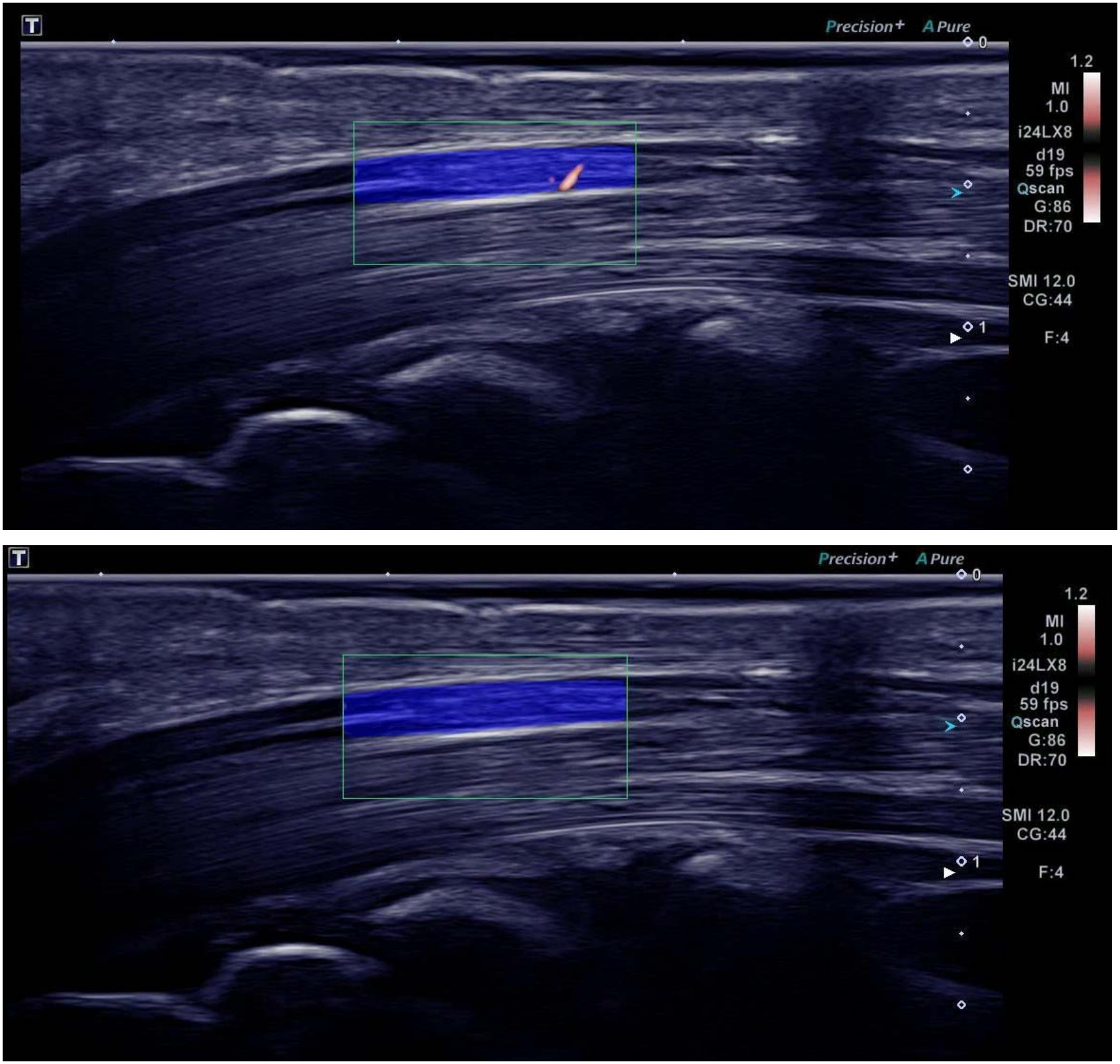
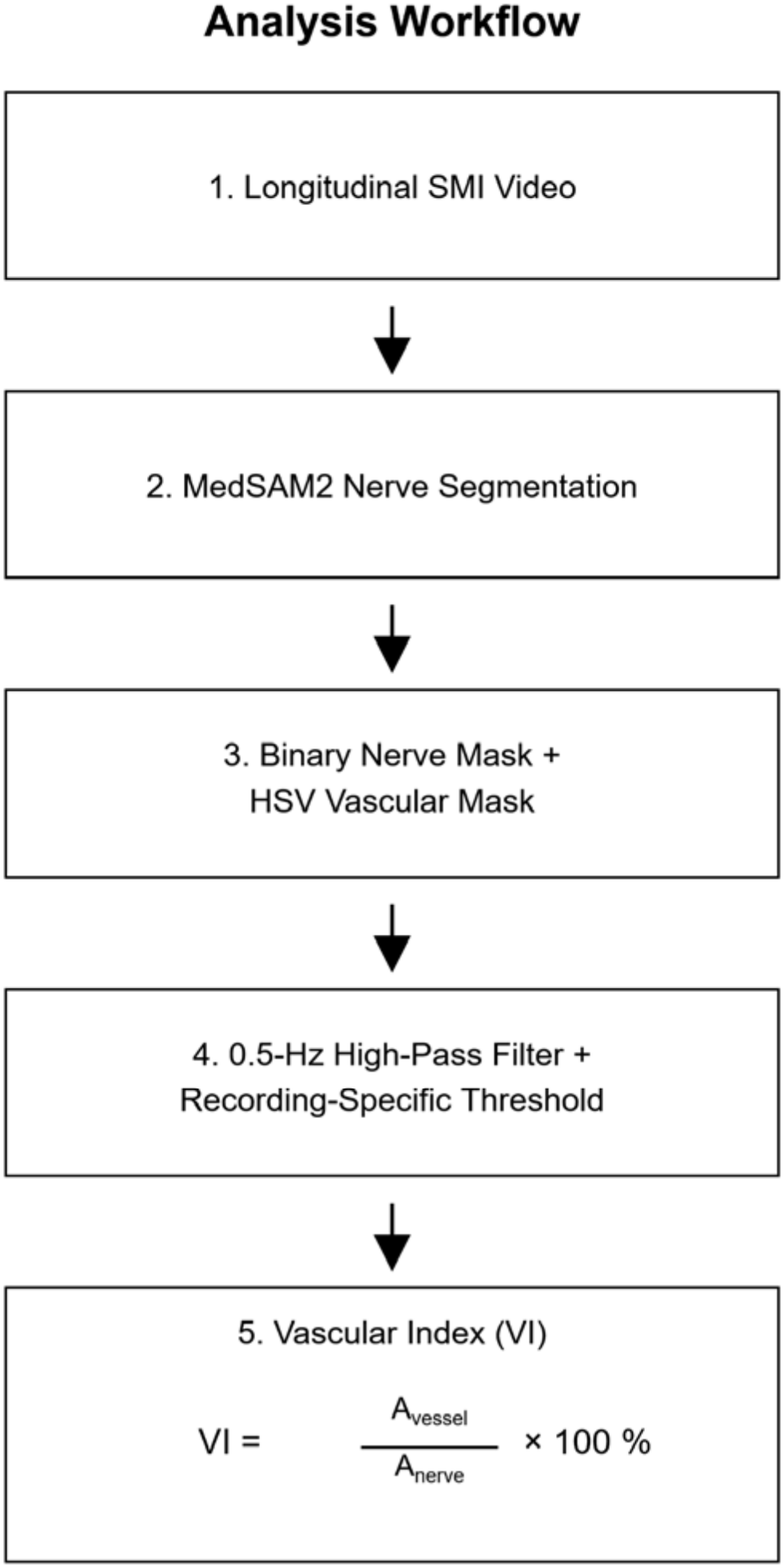
Analysis workflow. Longitudinal SMI video was segmented frame by frame with MedSAM2. The binary nerve mask and an HSV color mask isolated intraneural vascular pixels. The vascular-area series was high-pass filtered and thresholded before the vascular index was calculated. HSV, hue-saturation-value; SMI, Superb Microvascular Imaging.

Frame rate was read from the DICOM CineRate, RecommendedDisplayFrameRate, or FrameTime tags; 51 frames/s was used if no tag was available. The vascular-area time series was processed with a second-order Butterworth high-pass filter at 0.5 Hz using zero-phase forward-backward filtering. Peaks required a minimum prominence of one standard deviation of the filtered signal. A recording-specific signal threshold was defined as 50% of the 90th percentile of detected peak heights; if no peak was detected, the 3-standard-deviation threshold of the filtered signal was used. For valid frames above this threshold, VI was calculated as (filtered vascular pixel area/nerve pixel area) × 100%. The condition-level VI was the median of all valid frame-level values, limiting the influence of residual artifacts and outliers. The VI concept has previously been used for quantitative SMI assessment in other tissues and in CTS (Zhang et al. 2019; Yildiran et al. 2021).

### Statistical analysis

Analyses were performed in JASP version 0.96.0 (JASP Team, Amsterdam, the Netherlands). Statistical significance was set at α = 0.05. Shapiro-Wilk tests were applied to the 18 hand-position distributions. Because half of these distributions departed from normality and marked outliers were present, non-parametric tests were selected. A Friedman test was used to compare the 18 hand-position conditions, followed by Conover pairwise comparisons with Holm correction. A Wilcoxon signed-rank test was used to compare each participant’s dominant- and non-dominant-hand summaries. Kendall W and rank-biserial correlation were reported as effect-size estimates. Given the exploratory nature of the sample, the inferential results were interpreted as hypothesis-generating.

## RESULTS

### Participants and processing feasibility

All 12 participants completed bilateral imaging at all nine positions; no condition-level recordings were missing (Table 1). All 216 recordings were processed through the segmentation and vascular-signal pipeline. Vascular signals were detected in every participant, although some individual hand-position recordings yielded a VI of 0%. Visual review was required to confirm or correct MedSAM2 tracking, with additional bounding-box prompts provided when necessary.

**Table 1.** Participant characteristics.

| **Characteristic** | **Value** |
|---|---|
| Participants | 12 |
| Sex | 6 women; 6 men |
| Age, years | 31.3 ± 10.7 (range, 25-59) |
| Height, cm | 177.3 ± 12.6 |
| Body mass, kg | 70.1 ± 13.9 |
| Handedness | 11 right; 1 left |
| Smoking | 2 yes; 10 no |
| Hands measured | 24 |
| Positions per hand | 9 |
| Condition-level recordings | 216; no missing recordings |

**Data are mean ± standard deviation unless otherwise stated.**

### Vascular index across wrist positions

VI distributions were strongly right-skewed and heterogeneous. Across positions, group median VI ranged from 0.171% (neutral) to 0.513% (30 degrees extension) in the left hand and from 0.401% (40 degrees extension) to 0.597% (30 degrees extension) in the right hand (Table 2; Figure 4). Most position-specific medians were below 0.6%. A small number of high observations increased the means, most notably 21.47% in the right hand at 10 degrees of flexion, 10.89% in the right hand at 40 degrees of extension, and 10.68% in the left hand at 20 degrees of extension.

**Figure 4.**
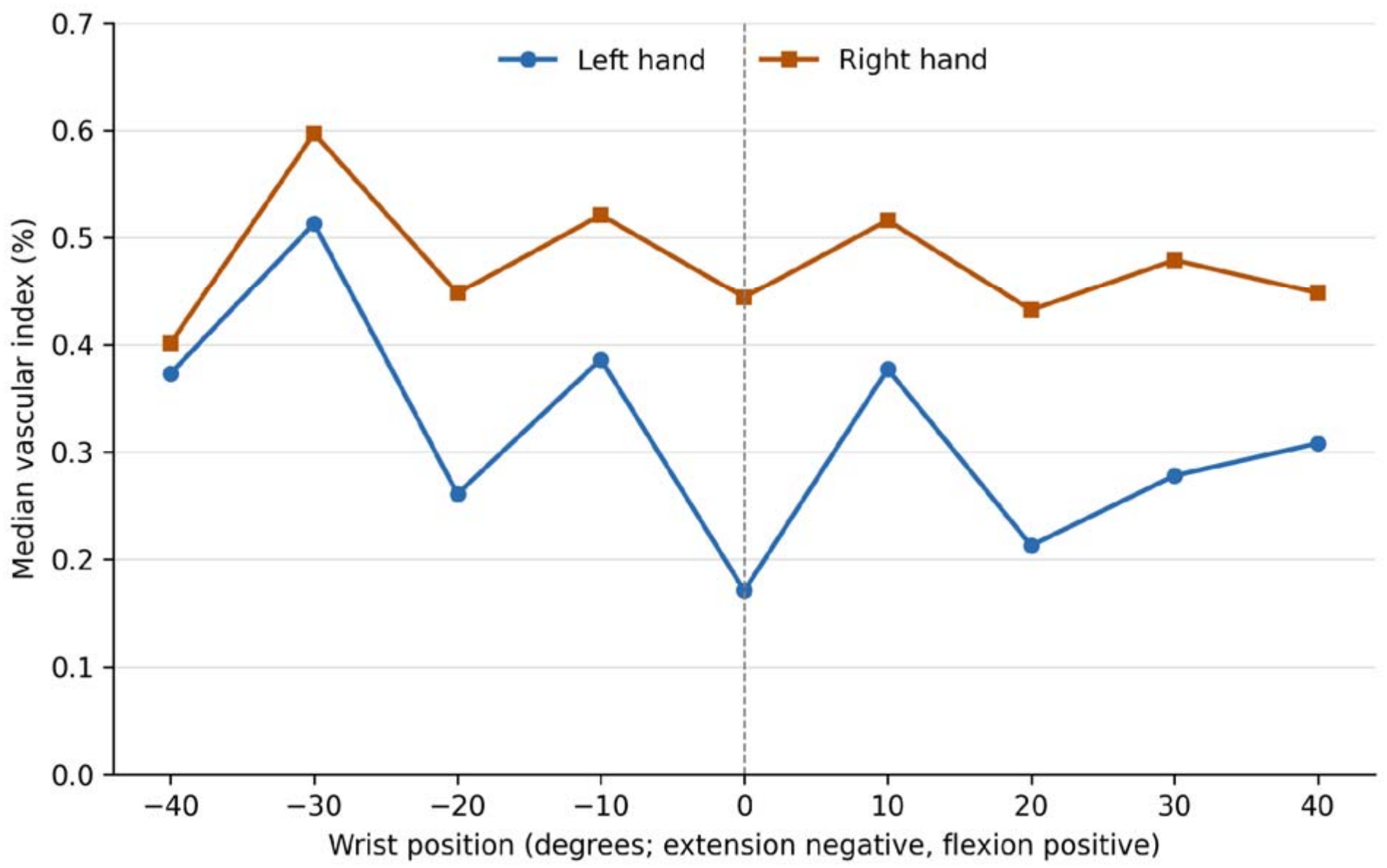
Group median vascular index at each wrist position. Values are descriptive medians across 12 participants for each hand; lines connect conditions for visualization and do not imply a linear trajectory. Negative angles indicate extension and positive angles indicate flexion.

**Table 2.** Vascular index by wrist position and hand.

| **Wrist position** | **Left median, %** | **Left mean ± SD, %** | **Right median, %** | **Right mean ± SD, %** |
|---|---|---|---|---|
| 40° extension | 0.373 | 0.823 ± 1.033 | 0.401 | 1.531 ± 3.019 |
| 30° extension | 0.513 | 1.066 ± 0.992 | 0.597 | 0.795 ± 0.635 |
| 20° extension | 0.261 | 1.383 ± 3.006 | 0.448 | 0.560 ± 0.403 |
| 10° extension | 0.386 | 0.419 ± 0.267 | 0.521 | 0.555 ± 0.264 |
| Neutral | 0.171 | 0.250 ± 0.222 | 0.444 | 0.548 ± 0.454 |
| 10° flexion | 0.377 | 0.370 ± 0.226 | 0.516 | 2.280 ± 6.057 |
| 20° flexion | 0.213 | 0.453 ± 0.573 | 0.432 | 0.465 ± 0.284 |
| 30° flexion | 0.278 | 0.336 ± 0.327 | 0.479 | 0.647 ± 0.673 |
| 40° flexion | 0.308 | 0.619 ± 0.720 | 0.448 | 0.562 ± 0.515 |

**Each value summarizes n = 12 participants at that hand-position condition. SD, standard deviation. A global Friedman test across all 18 hand-position combinations gave χ<sup>2</sup>(17) = 24.33, p = 0.111, Kendall’s W = 0.119.**

Nine of the 18 hand-position distributions departed significantly from normality. The Friedman test provided no evidence of a global difference among the 18 hand-position combinations (χ^2^(17) = 24.33, p = 0.111; Kendall’s W = 0.119). No Conover pairwise comparisons remained significant after Holm correction (all adjusted p-values> 0.05). The omnibus analysis, therefore, did not identify a global difference among the 18 combinations; it did not separately estimate wrist-angle, side, or interaction effects.

### Dominant versus non-dominant hand

The participant-level dominant-hand summary was descriptively higher (mean ± SD, 0.496% ± 0.330%) than the non-dominant-hand summary (0.398% ± 0.238%), but the paired difference was not significant (Wilcoxon W = 53.00, z = 1.098, p = 0.301). The rank-biserial correlation was 0.359. This exploratory comparison provided no evidence of a difference between dominant and non-dominant hand summaries.

## DISCUSSION

Using SMI together with human-in-the-loop video segmentation and automated pixel analysis, we quantified intraneural vascular signals in healthy adults. All 216 hand-position recordings could be processed. The global analysis provided no evidence of differences among the 18 hand-position combinations, and the dominant- and non-dominant-hand summaries did not differ statistically. These findings support the feasibility of applying the workflow to longitudinal ultrasound videos but do not establish its accuracy, reliability, or equivalence across conditions. The detection of vascular signals in all participants is consistent with prior evidence that SMI can visualize microvascular signals in healthy peripheral nerves (Deeg et al. 2023). However, VI varied substantially within and between participants, and no consistent position- or dominance-related pattern emerged. The absence of a global difference among the 18 hand-position combinations does not necessarily conflict with previous pulsed wave Doppler studies. Posture- and force-related changes in median nerve blood-flow velocity have been reported during wrist flexion, extension, and fingertip force (Wilson et al. 2017; Ehmke, Farias Zuniga, and Keir 2021). Pulsed Wave Doppler velocity and VI, however, represent distinct hemodynamic endpoints. Pulsed Wave Doppler measures flow velocity within a selected vessel (Wilson et al. 2017; Ehmke, Farias Zuniga, and Keir 2021), whereas VI represents the proportion of segmented nerve pixels containing color-coded vascular signals (Deeg et al. 2023). Flow velocity may therefore change without altering the spatial extent of detectable vascular signals, and changes in VI may occur independently of velocity (Deeg et al. 2023). The global analysis compared 18 combined hand-position conditions and therefore did not separately estimate the effects of wrist angle, side, and their interaction. Furthermore, the small sample provided limited power to detect subtle physiological differences. The findings should consequently be interpreted as showing that no reproducible effect was detected under the present experimental and analytical conditions, rather than demonstrating equivalence across wrist positions or between hands. The processing pipeline combined promptable tracking of the median nerve across consecutive frames with automated isolation and quantification of color-coded pixels within the nerve mask. MedSAM2 reduced the need to trace the nerve manually in every frame (Ma et al. 2025), while frame-wise masking restricted the vascular analysis to the nerve. Analyzing complete recordings also reduced dependence on a single manually selected image. Nevertheless, the workflow remained human-in-the-loop because initial prompts and occasional bounding-box corrections were required. Segmentation accuracy was not evaluated against expert annotations; therefore, the present findings establish feasibility but not the pipeline’s accuracy or reliability. VI should be interpreted as an image-derived measure of detectable vascular signals rather than a direct measure of absolute nerve perfusion. It may be influenced by flow velocity, vessel orientation, probe pressure, motion, acquisition settings, filtering, threshold selection, and image compression. Some of the observed variability may therefore have resulted from measurement conditions rather than physiological variation alone.

Strengths of the study include the bilateral repeated-measures design, the assessment of nine evenly spaced wrist positions, and the analysis of complete video recordings. The positioning brace and gel reservoir helped standardize wrist angle and reduce movement and direct probe compression. In addition, the segmentation, filtering, and pixel-classification procedures were explicitly defined. The study is limited by its convenience sample of 12 predominantly young healthy adults. It therefore cannot establish physiological reference values, and small posture- or dominance-related effects may have remained undetected. Eleven participants were right-handed, limiting the generalizability of the dominance analysis. Ultrasound acquisition was performed by a single operator in training, and variations in probe pressure, orientation, or motion may have contributed to signal variability despite the standardized setup (Ohrndorf et al. 2010). Neither segmentation reliability nor VI repeatability was assessed, and manual quality control was neither blinded nor evaluated for inter-rater reliability. Moreover, recording-specific acquisition settings and adaptive signal thresholds may have affected between-condition comparisons, whereas the HSV classification boundaries remained fixed. The influence of these processing decisions on VI is unknown.

Future studies should validate MedSAM2 segmentations against expert manual annotations and assess the test–retest, intra-rater, and inter-rater reliability of the complete workflow. Acquisition settings, probe pressure, threshold selection, and condition order should be standardized prospectively. Larger, more diverse, and more balanced-handed healthy cohorts are needed to characterize physiological variability and detect potentially small effects of wrist position or dominance. Statistical models that separately estimate wrist-angle, side, and dominance effects may provide more specific insights. Comparisons with complementary measurements of blood flow velocity could further clarify the physiological information captured by pixel-based VI.

## CONCLUSION

SMI combined with promptable video segmentation enabled pixel-level quantification of intraneural vascular signals in healthy adults. In this small exploratory sample, no global difference among the 18 hand-position combinations or between dominant and non-dominant hand summaries was detected. Further validation is required to establish the workflow’s accuracy and reliability and to determine the physiological and technical sources of variation in VI.

## ACKNOWLEDGMENTS

The authors thank all volunteers who participated in the study.

## FUNDING

This research received no specific grant from any funding agency in the public, commercial, or not-for-profit sectors.

## CONFLICT OF INTEREST

### Competing interests

The authors declare no conflicts of interest.

## AUTHOR CONTRIBUTIONS

Judith Reiterer: Conceptualization, Methodology, Investigation, Software, Formal analysis, Visualization, Writing - original draft. Jannik Scheuber: Conceptualization, Investigation, Writing - review and editing. Oliver Röhrle: Conceptualization, Resources, Supervision, Writing - review and editing. Benedict Kleiser: Methodology, Writing - review and editing. Christian Bleiler: Conceptualization, Methodology, Supervision, Writing - review and editing. Justus Marquetand: Conceptualization, Methodology, Resources, Supervision, Writing - review and editing. All authors read and approved the final manuscript.

## DATA AVAILABILITY STATEMENT

The anonymized ultrasound video recordings analyzed in this study are publicly available in DaRUS, the University of Stuttgart’s research data repository, at https://doi.org/10.18419/DARUS-6538 (Reiterer et al. 2026). The analysis code is available from the corresponding author upon reasonable request.

## ETHICS STATEMENT

The study was conducted in accordance with the Declaration of Helsinki and approved by the Ethics Committee of the University of Tübingen (reference 770/2020BO2).

**Oral informed consent was obtained from all participants before data acquisition**.

### Consent for publication

Written informed consent for publication of the images in Figure 1 was obtained from the individuals shown.

### Permission to reproduce material from other sources

Not applicable; all figures are original.

### Clinical trial registration

Not applicable; this observational study was not a clinical trial.

## GENERATIVE AI DISCLOSURE

During the preparation of this work, the authors used ChatGPT (OpenAI, San Francisco, CA, USA) to restructure the initial manuscript draft and check reference metadata. After using this tool, the authors reviewed and edited the output and take full responsibility for the content of the submitted manuscript.

## Notes

https://doi.org/10.18419/DARUS-6538

### Competing Interest Statement

The authors have declared no competing interest.

